# The Src-family kinase Lyn suppresses TLR7-driven emergency myelopoiesis

**DOI:** 10.64898/2026.12.13.771246

**Authors:** Monica L. Sauer, Natalie K. Thulin, Evan J. Boerboom, Joseph T. Greene, Jessica A. Hamerman, Tanya S. Freedman

## Abstract

Emergency myelopoiesis, inflammation-induced expansion of myeloid cells, is important for pathogen control, but unresolved inflammation can drive chronic myelopoiesis and autoimmunity. In humans and mice, loss of the Src-family kinase Lyn or chronic activation of Toll-like-receptor (TLR)7 promotes autoimmunity, with co-deletion of the TLR adaptor MyD88 in murine models protecting against disease. Studying early myeloproliferation in Lyn-knockout (Lyn^KO^) mice has been hampered by heterogeneous disease progression over 8+ months and cell-type-specific differences in Lyn function. To synchronize disease onset and reveal cell-specific responses, we combined Lyn knockout with chronic TLR7 activation and assessed responses in bone marrow and spleen. Using this approach, we have discovered a cell-specific function for Lyn in preventing accumulation of granulocyte-monocyte progenitors (GMPs), granulocytes, and classical monocytes. Rather than completing their typical progression to intermediate and patrolling monocytes, the classical monocytes expand and differentiate into inflammatory hemophagocytes, with evidence of pro-inflammatory functionalization. We have also found cell-specific sexual dimorphism in the requirement for Lyn expression: female mice expressing only one of the two Lyn isoforms (LynA or LynB) are more sensitized than males to TLR7-induced expansion of granulocyte and monocytes. Thus, Lyn restrains emergency myelopoiesis in a monocyte- and granulocyte-specific manner to protect against dysregulated inflammation.

## Introduction

Hematopoietic stem cells (HSCs) are regulated by cytokines that maintain quiescence and homeostatic proliferation, ensuring a steady output of lymphoid and myeloid cells. Self-renewing HSCs express high levels of Stem-cell antigen (Sca)-1, which is important for maintaining quiescence and self-renewal (1). Sca-1 is downregulated as HSCs differentiate into myeloid progenitor cells. During periods of infection or inflammation, HSCs and myeloid progenitors in the bone marrow respond to regenerative or inflammatory stimuli, such as G-CSF, M-CSF, Tumor Necrosis Factor (TNF), or interferons (IFNs), quickly expanding and differentiating into mature myeloid cells in a process known as emergency myelopoiesis (2). After resolution of the infection or inflammation, HSCs and progenitor populations typically return to homeostasis. If resolution fails, however, dysregulated emergency myelopoiesis can drive chronic inflammation (2) and progression of autoimmune diseases such as systemic lupus erythematosus (SLE) (3) and juvenile idiopathic arthritis (4).

Chronic TLR7 signaling, driven by TLR7 overexpression (in TLR7.1 mice) or chronic topical treatment of wild-type (WT) mice with a selective agonist of murine TLR7 (R848), drives emergency myelopoiesis, reflected in an increase in bone-marrow myeloid progenitors and circulating and splenic myeloid cells (5, 6). In TLR7.1 mice, two specific subsets are expanded: (i) bone-marrow granulocyte-monocyte progenitors (GMPs) and (ii) a subset of GMPs that regain Sca-1 expression in response to type-I IFNs (6). Sca-1 is also thought to promote proliferation of HSCs in response to type-I IFNs (7, 8). Correspondingly, TLR7.1 mice have type-I-interferon-dependent expansion of splenic monocytes, neutrophils, and some subsets of dendritic cells (DCs) (6). TLR7 signaling also promotes differentiation of monocytes into inflammatory hemophagocytes (iHPCs), which, like red-pulp macrophages, phagocytose erythrocytes. Unlike macrophages, however, iHPCs have only been found in inflammatory settings, such as during chronic TLR7/TLR9 signaling or during infection with *Plasmodium yoelii* 17XNL, where they contribute to anemia (9).

In humans, gain-of-function variants of *TLR7* drive autoimmune diseases such as SLE (10–12). TLR7.1 mice also develop lupus-like disease, with splenomegaly, glomerulonephritis, and production of autoantibodies (13). WT mice treated for 8-12 weeks with the TLR7 agonist R848 develop a similar autoimmune condition (14, 15). While it is evident that chronic TLR7 signaling can drive emergency myelopoiesis and promote the accumulation of pro-inflammatory myeloid cells, it is unclear how this process is regulated.

Our group and others have shown that Lyn-knockout (Lyn^KO^) mice develop a spontaneous autoimmune disease with similarities to SLE, including B-cell lymphopenia, dysregulated and autoreactive signaling in surviving B cells, and splenomegaly (16–24). The Src-family kinase Lyn has been implicated in regulating TLR7 signaling, but the net systemic role of Lyn is a complex effect of pro-inflammatory and immunosuppressive contributions in distinct, interacting immune subsets, limiting phenotypic prediction (25, 26). For instance, Lyn suppresses TLR7 signaling in splenic conventional, plasmacytoid, and bone-marrow-derived DCs (27–29) but promotes TLR7 signaling in bone-marrow-derived macrophages (30), complicating interpretation of systemic phenotypes.

Moreover, Lyn is expressed in two splice variants (LynA and LynB), which are regulated differentially in a cell-type-specific manner (31–34). Our group generated single-isoform LynA^KO^ and LynB^KO^ mice and found that loss of LynB, the more highly expressed isoform in most immune cells, is the dominant driver of autoimmunity (24). Interestingly, conditional deletion of Lyn either in B cells (with Cre expression driven by the *CD79a* promoter) or in DCs (*Cd11c* promoter) is sufficient to promote disease, and co-deletion of the TLR adaptor MyD88 prevents this progression, suggesting that the net function of Lyn is to suppress inflammation (29, 35). While it is evident that Lyn limits the effects of chronic TLR signaling in B cells and DCs, it is still unclear whether Lyn suppresses or promotes TLR7 signaling in cell populations relevant to emergency myelopoiesis.

Despite the extreme (10:1) bias of SLE toward women (36, 37), male and female Lyn^KO^ mice develop similar diseases (24). Female single-isoform LynA^KO^ mice, however, develop more severe splenomegaly than their male counterparts, and female LynA^KO^ and LynB^KO^ mice express more pro-inflammatory markers (24). Intriguingly, the dimorphic phenotypes in the single-isoform Lyn knockouts are driven almost exclusively by monocytes and macrophages, suggesting cell-specific requirements for Lyn in regulating pro-inflammatory signaling by mononuclear phagocytes in females (24).

A limitation of the Lyn^KO^ model of spontaneous autoimmunity is the heterogeneity of disease progression among individual animals over the course of 8+ months. To address this problem, synchronize disease onset, and study the early stages of myeloproliferation and disease progression, we combined chronic TLR7 agonism with our Lyn-knockout models. Using this approach, we have discovered a primary function of Lyn in restraining emergency myelopoiesis, splenomegaly, and early hallmarks of chronic inflammation. Complete Lyn knockout led to increased sensitivity to TLR7-induced upregulation of pro-inflammatory markers on monocytes and red-pulp macrophages and accumulation of inflammation-induced Sca-1^+^ GMPs in the bone marrow in young mice, indicating that Lyn is required to suppress basal inflammation in mononuclear phagocyte and granulocyte pathways but not in DCs. Intriguingly, within single-isoform LynA^KO^ and LynB^KO^ mice, female mice were more sensitized than males to TLR7 activation, resulting in increased numbers of splenic iHPCs. Together, our results reveal a role for Lyn in protecting against early drivers of autoimmunity. Lyn is required to prevent overproduction of myeloid cells during emergency myelopoiesis, with a more stringent requirement in females subjected to chronic TLR7 agonism.

## Methods

### Mouse strains and housing

Experimental LynA^KO^, LynB^KO^ (24), and Lyn^KO^ (16) mice were bred on a C57BL/6 background. To achieve WT-like expression of the remaining isoform in the single-isoform Lyn knockouts, we used heterozygous F1 progeny from homozygous single-isoform (LynA^-/-^LynB^+/+^ or LynA^+/+^LynB^-/-^) and Lyn^KO^ (LynA^-/-^LynB^-/-^) breeders resulting in either LynA^KO^ (LynA^-/-^LynB^+/-^) or LynB^KO^ (LynA^+/-^LynB^-/-^) experimental mice (24). Animals were housed in specific-pathogen-free facilities under the supervision of a licensed veterinarian and supporting staff. Breeding and experimental mice were genotyped via real-time PCR (Transnetyx Inc., Memphis, TN).

### Study approval

Animal use complied with University of Minnesota and National Institutes of Health policy (Animal Welfare Assurance number A3456-01) and Institutional Animal Care and Use Committee (protocol 2506-43046A).

### Sex as a biological variable

Male (M) and female (F) mice were used in similar numbers for all experiments. Where no evidence of dimorphism was observed, males and females were analyzed together. Exceptions are noted in the figure legends.

### R848 treatment in vivo

Thirteen-to-fifteen-week-old mice were treated every other day for 2-4 weeks with 100 µg R848 (Enzo ALX-420-038-M025) or vehicle (histological-grade acetone; Millipore Sigma, 534064) on the dorsal side of the untagged ear (5, 14, 15). R848-treated mice and vehicle-treated mice were housed separately to prevent cross-contamination. Males and females of all genotypes were tested, and littermate controls were used when possible.

### Isolation of splenocytes and bone marrow

Spleens were extracted and lysed in digestion buffer (RPMI, 1% FBS, 0.2 mg/mL Collagenase IV, 37.5 µg/mL DNase I, 1 U/mL Heparin D sodium, 1 mM CaCl_2_, 1 mM MgCl_2_) or by splenic injection of 100 µL Liberase TL (Millipore Sigma 5401020001). After 25 min at 37°C/5% CO_2_, splenocytes were filtered through a 40-µm strainer (Celltreat 229481) and washed with 0.5% bovine serum albumin (BSA), 0.15% cell-dissociation buffer in phosphate-buffered saline (PBS). Filtered splenocytes and femoral/tibial bone-marrow cells were subjected to erythrocyte lysis for 5 min at 4°C in 150 mM NH_4_Cl, 10 mM KHCO_3_, and 0.1 mM EDTA. Cells were then washed, counted, and aliquoted for further analysis.

### Flow cytometry

Single-cell suspensions were stained 1 h at 4°C with antibodies in 2% FBS and 2 mM EDTA in PBS without Ca^2+^/Mg^2+^. For intracellular staining, cells were treated 20 min at 4°C with Cytofix/Cytoperm solution (BD Biosciences), washed in BD Perm/Wash buffer, and stained overnight at 4°C. Following washing, samples were resuspended in PBS with 0.5% paraformaldehyde. Flow cytometry was performed on a LSRFortessa X-20 (BD Biosciences), and data were analyzed using FlowJo software (Waters Biosciences). Antibodies were obtained from BioLegend (Ter119 TER-119 APC/PE, CD45 30-F11 AF700, CD80 B7-1/16-10A1 PerCp-Cy5.5, CD86 B7-2/PO3 PerCp-Cy5.5, Ly6G 1A8 BV421/PE, CD170/Siglec-F S17007L BV421, I-A/I-E M5/114.15.2 BV510, F4/80 BM8 BV650, CD64 X54-5/7.1 BV711, Ly6C HK1.4 BV785/PE-Dazzle, CD11b M1/70 BUV395/BV711, CD11c HL3 BUV737, TREML4 16E5 PE, CD31 390 PE-Cy7, CD38 90 AF700, CD21/35 7E9 FITC, GL7 PerCP-Cy5.5, CD138 281-2 BV421, Blimp-1 6D3 BV421, CD19 6D5 BV711/PE, CD45 30-F11 BUV496, B220 RA3-6B2 BUV737/PE, IgM RMM-1 PE-Cy7, Sca-1 D7 PerCp-Cy5.5/APC, CD115 AFS98 BV605, CD135 A2F10 APC, CD34 RAM34/SA376A4 FITC/AF700/BV421, NK1.1 S17016D PE, CD3ε 145-2C11 FITC), BD Biosciences (Intracellular Ig 550589 PE, CD170/Siglec-F E50-2440 PE), Tonbo Biosciences (Ghost Dye Red), and Thermo Fisher Scientific (VCAM-1 429 FITC, CD117 2B8 PE-Cy7).

### Monocyte isolation and treatment

Following erythrocyte lysis and filtration, monocytes were isolated from bone marrow using EasySep Mouse Monocyte Isolation Kits (StemCell 19862). Enriched cells were assessed via flow cytometry (Live/Dead^-^, CD45^+^, SiglecF^-^, Ly6G^-^, F4/80^-^, MHCII^-^, CD11c^-^, CD64^+^, CD11b^+^, and Ly6C^+^TREML4^-^ for classical monocytes, Ly6C^-^TREML4^+^ for patrolling monocytes, and Ly6C^+^TREML4^+^ for intermediate monocytes). Samples were typically ∼95% classical monocytes. Cells were counted and aliquoted in 150 µL RPMI-1640, 10% heat-inactivated FBS, 10 mM HEPES, 1 mM sodium pyruvate, 2 mM L-glutamine, 1% Penicillin/Streptomycin, and 50 µM fresh β-mercaptoethanol. After resting 1 h at 37°C/5% CO_2_, a final concentration of 100 ng/mL R848 was applied for 24 h. Supernatants were frozen and stored at −80°C.

### ELISA

Culture supernatants were assayed for TNF using DuoSet ELISA Kits with seven-point standard curves (R&D Systems, Minneapolis, MN; DY410). An Infinite 200 PRO plate reader (Tecan Life Sciences, Männedorf, Switzerland) was used to measure the absorbance of each well at 450 nm (A450), with 540-nm background correction. The average zero standard was subtracted from the average of each standard or sample. A standard curve was created by plotting log(A450) by log[standard], with linear-regression analysis in GraphPad Prism v.9.1.2 (GraphPad Software, Boston, MA).

### AI disclosure

No generative AI tools were used for the original research or writing of this article.

### Statistics

Statistical analysis was performed with Prism software. In scatter plots, data are presented as mean ± standard error of the mean (SEM), with significance assessed via 1-way or 2-way ANOVA with appropriate tests for multiple comparisons: \*\*\*\**P* < 0.0001, ***P < 0.002, **P < 0.01, and *P < 0.05. When comparing two groups, significance was assessed using nonparametric Mann-Whitney t-test. Outliers were identified using robust regression and outlier removal (ROUT) analysis (Q = 1%), and n values reflect measurements of samples, cells, or tissues derived from different individual animals, pooled from at least 3 independent experimental days or time-courses unless otherwise stated.

### Data availability

Data supporting the findings of this study are available in the supplement and from the corresponding author upon request.

## Results

### Lyn suppresses myeloproliferation in response to chronic TLR7 signaling

We synchronized disease onset with repeated topical application of an agonist of murine TLR7, R848, to the ears of WT and Lyn^KO^ mice aged 13-15 weeks **(Figure 1A)**, an age before Lyn^KO^ mice develop splenomegaly spontaneously. After 4 weeks of R848 treatment, both WT and Lyn^KO^ mice had enlarged spleens, but Lyn deletion doubled the effect of R848 on spleen mass **(Figure 1B-C)**. The 4-week R848 treatment drove even more severe splenomegaly than found previously in 9-month-old Lyn^KO^ mice (24). To define the cell populations contributing to this phenotype, we used flow cytometry to identify and count cells in splenocyte suspensions. By 4 weeks, spleens from R848-treated WT and Lyn^KO^ mice contained 4-6-fold more nonhematopoietic (CD45^-^) cells than their vehicle-treated counterparts **(Figure 1D, Supplemental Figure 1A).** Although numbers of nonhematopoietic cells trended higher in R848-treated Lyn^KO^ mice than R848-treated WT mice, this subtle difference disappeared after correction for spleen mass, suggesting that nonhematopoietic cells expand in response to chronic TLR7 agonism as an effect of overall spleen enlargement rather than a specific enrichment for these cell types **(Figure 1E).**

**Figure 1.**
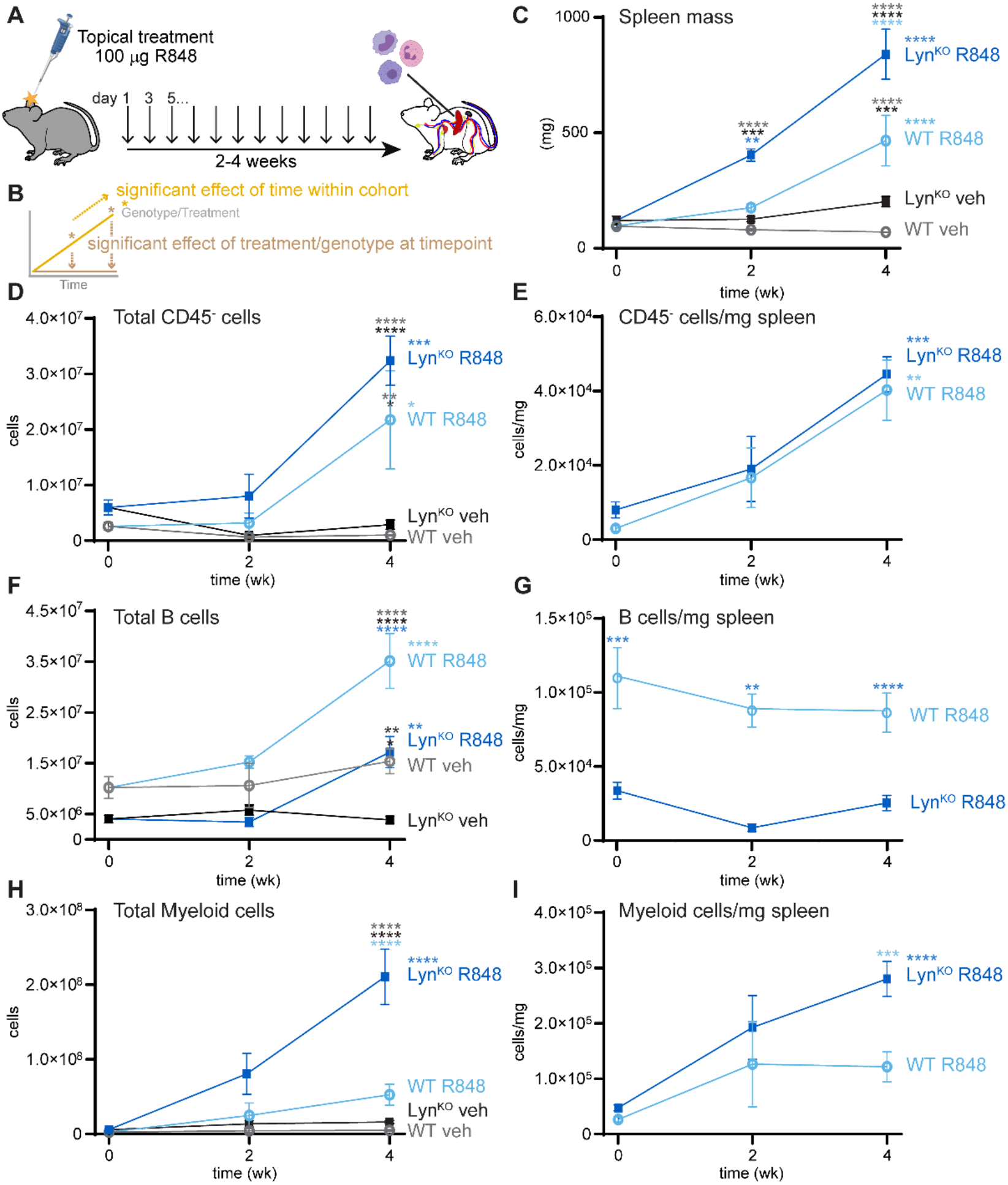
Lyn suppresses TLR7-driven myeloproliferation and splenomegaly. **(A)** Experimental workflow, with 30 µL acetone alone (veh) or with 100 µg R848 applied every other day to the untagged ear of each mouse. **(B)** In subsequent panels asterisks above the genotype/treatment label indicate a significant difference within a cohort over time. Asterisks above a timepoint indicate a significant difference between cohorts at that time, with the comparator indicated by color. Where asterisks are not shown, no significant (ns) differences were detected. **(C)** Spleen mass of R848-treated or vehicle-treated mice, aged 13-15 weeks at endpoint, across 3 independent experimental timelines. Error bars reflect the standard error of the mean (SEM) from a total of (n =) 7-9 mice (2M/5F veh, 4M/5F R848 for both genotypes); where not visible, error bars are smaller than the data-point symbol. Significance (Sig.) was assessed via 2-way ANOVA with Tukey’s test for multiple comparisons. In all figures, \*\*\*\**P* < 0.0001, ***P < 0.002, **P < 0.01, *P < 0.05. **(D-I)** Flow-cytometry analysis of splenocyte subsets, with total cell numbers quantified using counting beads. **(D)** Quantification of total splenic CD45^-^ cells. **(E)** Data from (D) corrected for differences in spleen mass among individual mice**. (F)** Total splenic B cells (CD19^+^B220^+^). **(G)** Data from (F) corrected for spleen mass**. (H)** Total splenic myeloid cells, quantified by adding numbers of granulocytes (Ly6G^+^ neutrophils and SiglecF^+^ eosinophils), red-pulp macrophages (VCAM^+^F4/80^+^CD31^+^), cDCs (MHCII^+^CD11c^+^), iHPCs (CD11c^+^CD31^+^CD11b^+^MHCII^-^), classical monocytes (cMono: CD11b^+^Ly6C^high^TREML4^-^), intermediate (int) monocytes (iMono: CD11b^+^Ly6C^int^TREML4^int^), and patrolling monocytes (pMono: CD11b^+^Ly6C^-^TREML4^+^). **(I)** Data from (H) corrected for spleen mass. Images created in BioRender, Prism, and Adobe Illustrator.

Lyn^KO^ mice have severe B-cell lymphopenia due to increased apoptosis during transitional-stage B-cell development (38). TLR7 signaling, however, drives proliferation and accumulation of mature B cells (39, 40). Accordingly, although total B-cell numbers in spleens from Lyn^KO^ mice were characteristically low, they increased with R848 treatment, in proportion to WT B cells **(Figure 1F, Supplemental Figure 1B)**. As with nonhematopoietic cells, however, when corrected for total spleen mass, B cells were not specifically enriched, merely keeping pace with the enlarging spleen **(Figure 1G**).

In contrast, Lyn^KO^ myeloid cells were profoundly and specifically expanded in number in R848 treated mice, 4-fold more than in WT mice **(Figure 1H, Supplemental Figure 2)**. Furthermore, while myeloid-cell expansion in R848-treated WT mice kept pace with other cell types during spleen expansion, myeloid cells in R848-treated Lyn^KO^ mice were selectively enriched, unlike in R848-treated WT mice **(Figure 1I)**. Together, these results reveal an antagonism between Lyn and TLR7 in regulating the total cellularity and composition of the spleen. While R848-induced increases in nonhematopoietic cells and B cells are largely Lyn-independent, increases in myeloid-cell numbers are more sensitive to the combined loss of Lyn expression and TLR signaling.

### Lyn knockout exacerbates emergency myelopoiesis in response to chronic TLR7 activation

We next performed subsetting analysis to identify cell-specific effects of Lyn knockout and TLR7 agonism on myeloid populations. After 4 weeks, R848-treated WT mice only trended toward an expansion of splenic granulocytes. Lyn^KO^ mice, however, were profoundly sensitized to chronic R848 treatment, with 3-4-fold greater enrichment of splenic granulocytes **(Figure 2A)** and classical monocytes **(Figure 2B-C)** than either vehicle-treated Lyn^KO^ or R848-treated WT. This selective effect of combined Lyn deletion and TLR7 agonism on granulocytes and monocytes was also reflected in a massive expansion of total granulocyte and monocyte numbers in the spleen, with Lyn knockout profoundly exacerbating the effect of R848 **(Supplemental Figure 3A-B)**. In contrast, cDCs **(Figure 2D)** and red-pulp macrophages **(Figure 2E)** were not enriched by either Lyn deletion or R848 treatment. Although their total numbers increased in mice with severe splenomegaly, these populations expanded less than did granulocytes and monocytes **(Supplemental Figure 3C-F)**. The effect of TLR7 activation and Lyn deletion on myeloid-cell expansion, therefore, is cell-specific, skewing the myeloid-cell content of the spleen in favor of granulocytes and monocytes and away from DCs and red-pulp macrophages.

**Figure 2.**
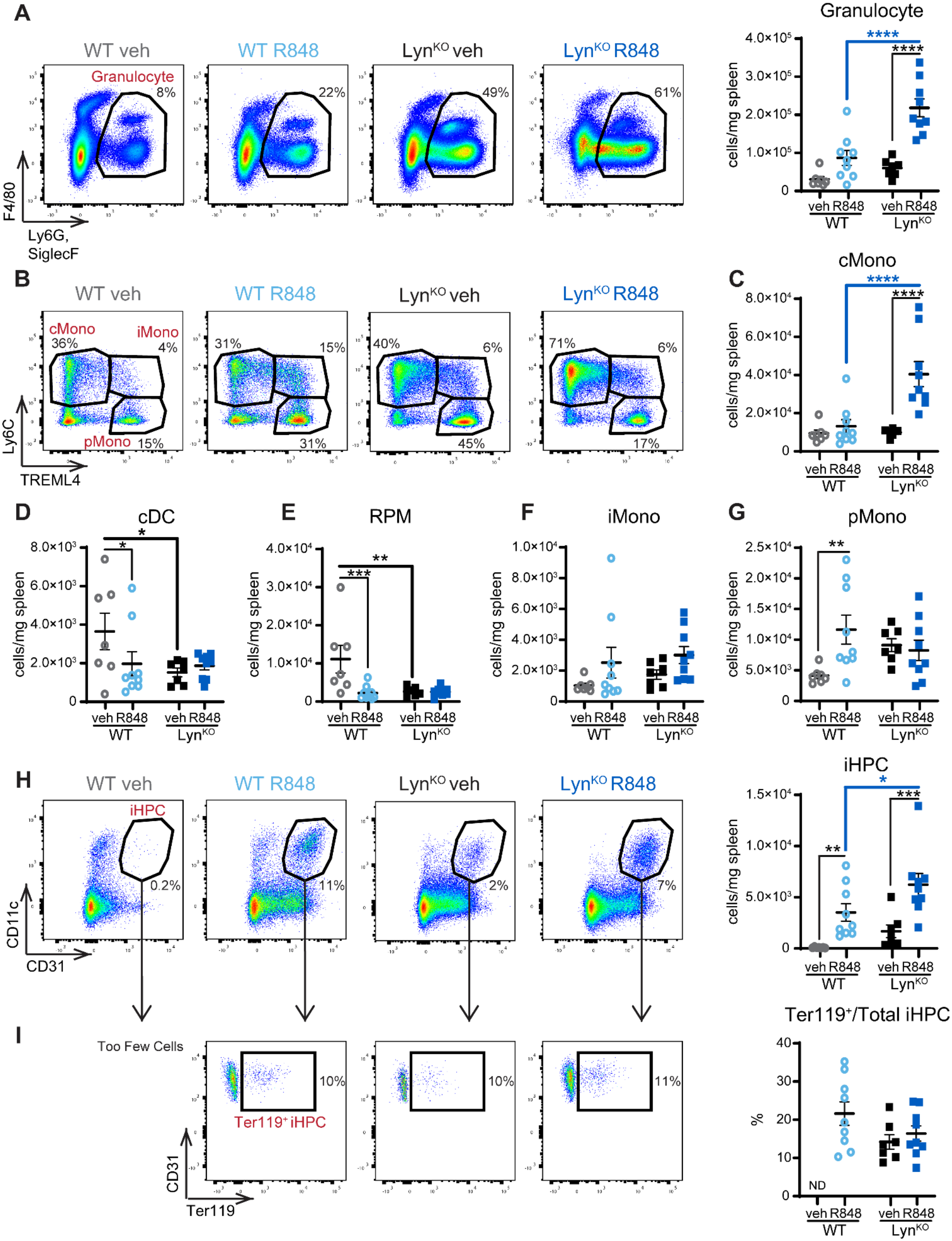
Selective enrichment of granulocytes, classical monocytes, and iHPCs in spleens from R848-treated Lyn^KO^ mice. Myeloid-cell populations after 4-week treatments in Figure 1; counting beads were used to quantify splenocytes, with the full gating scheme shown in Supplemental Figure 2. **(A)** Representative flow-cytometry plots showing granulocytes (Ly6G^+^ neutrophils and SiglecF^+^ eosinophils) in each treatment group and quantification of granulocytes, corrected for spleen mass. In all panels, error bars show SEM; n = 6-9. Sig.: 2-way ANOVA with Fisher’s Least Significant Difference (LSD) test. **(B)** Representative flow-cytometry plots showing classical monocytes (cMono), intermediate monocytes (iMono), and patrolling monocytes (pMono) in each treatment group. Quantification of **(C)** classical monocytes (CD11b^+^Ly6C^+^TREML4^-^), **(D)** conventional DCs (cDC: MHCII^+^CD11c^+^) and **(E)** red-pulp macrophages (RPM: VCAM^+^CD31^+^F4/80^+^), **(F)** intermediate monocytes (CD11b^+^Ly6C^int^TREML4^int^) and **(G)** patrolling monocytes (CD11b^+^Ly6C^-^TREML4^+^). **(H)** Representative flow-cytometry plots showing iHPCs in each treatment group and quantification of iHPCs (CD11c^+^CD31^+^CD11b^+^MHCII^-^). **(I)** Representative flow-cytometry plots showing Ter119^+^ staining of iHPCs and quantification of Ter119-positivity within the iHPC population. As vehicle-treated WT mice lack iHPCs, Ter119-positivity in this treatment group was not determined (ND).

As monocytes age, they typically lose Ly6C expression and upregulate receptors such as TREML4 (Triggering Receptor Expressed on Myeloid cells-like 4), which modulate inflammation by amplifying TLR7, TLR9, and TLR13 signaling and enhance antigen presentation (41, 42). To our surprise, the profound enrichment of precursor classical monocytes in R848-treated Lyn^KO^ mice did not lead to similar enrichment of intermediate and patrolling monocytes **(Figure 2F-G, Supplemental Figure 3G-H)** beyond the effects of the Lyn^KO^ genotype itself (24, 43). Thus, the expansion of classical monocytes in response to TLR7 activation, massively amplified in the absence of Lyn expression, does not progress along the normal developmental trajectory from intermediate to patrolling monocytes.

We observed previously that chronic TLR7 signaling induces Ly6C^+^ monocytes along an alternative differentiation pathway into erythrocyte-engulfing iHPCs, which are not typically present in uninflamed mice (9). We found iHPCs in spleens from R848-treated WT and Lyn^KO^ mice, with the combination of R848 treatment and Lyn deletion having the greatest effects **(Figure 2H, Supplemental Figure 3I)**. Unlike WT, iHPCs were found in spleens from vehicle-treated Lyn^KO^ mice, suggesting that systemic Lyn expression suppresses iHPC development. As an indicator of iHPC function, we performed intracellular staining for the erythrocyte marker Ter119 (9). Comparable frequency of Ter119+ iHPCs were found in all splenic samples with iHPCs (vehicle-treated Lyn^KO^ and R848-treated WT and Lyn^KO^), suggesting that these expanded populations are true, functional hemophagocytes **(Figure 2I)**. Together, this suggests a role for Lyn in suppressing TLR7 responses, including iHPC differentiation, but not in the primary hemophagocytic function of these cells.

### Lyn^KO^ monocytes and iHPCs upregulate markers of inflammation and have increased pro-inflammatory responses to TLR7 stimulation

Myeloid cells in aged Lyn^KO^ mice upregulate markers of inflammation (24), and TLR7 activation itself has been reported to induce upregulation of pro-inflammatory markers, including the T-cell costimulatory molecules CD80 and/or CD86 (44, 45). We therefore investigated whether TLR7 activation and Lyn knockout have a combinatorial effect on pro-inflammatory functionalization. To our surprise, we found that Lyn knockout, not R848 treatment, was the major driver of CD80/86 upregulation in splenic mononuclear phagocytes. CD80/86 was upregulated 2-fold on Lyn^KO^ classical monocytes **(Figure 3A)**, red-pulp macrophages **(Figure 3B)**, and iHPCs **(Figure 3C)**. R848 treatment did not significantly increase CD80/86 expression in either WT or Lyn^KO^ spleens.

**Figure 3.**
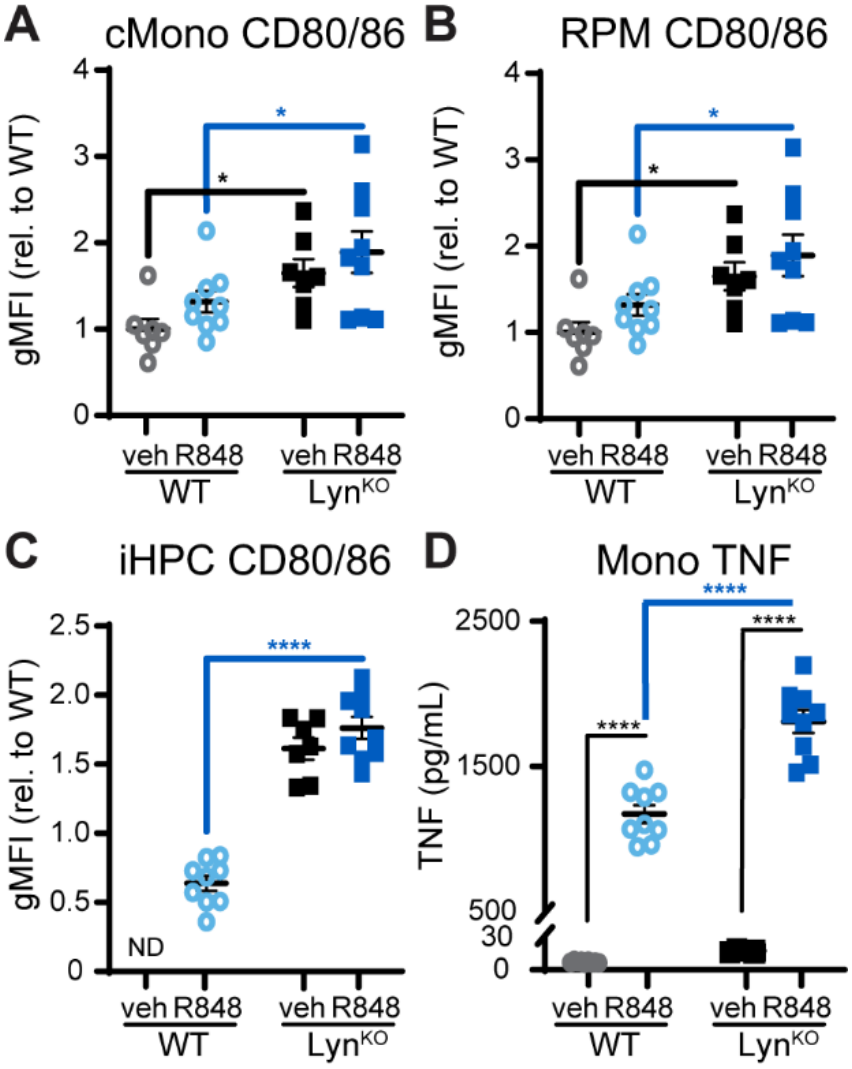
Differential contributions of Lyn knockout and R848 treatment to pro-inflammatory responses in mononuclear phagocytes. Relative (rel.) geometric mean fluorescence intensity (gMFI) of CD80/86 staining in splenic populations of **(A)** classical monocytes, **(B)** red-pulp macrophages, and **(C)** iHPCs from 4-week treatments in Figure 2. **(D)** TNF secretion from magnetically enriched WT and Lyn^KO^ bone-marrow monocytes treated 24 h with vehicle or 100 ng/mL R848, quantified by ELISA. Error bars: SEM; n = 6-9. Sig.: 2-way ANOVA with Fisher’s LSD test.

Lyn appears to have cell-type-specific functions in suppressing or promoting TLR signaling. For instance, Lyn suppresses production of pro-inflammatory cytokines by DCs in response to TLR7 signaling (27–29). While there are conflicting reports for macrophages (46–48), we have found that Lyn expression promotes TLR7 signaling in bone-marrow-derived macrophages (30). As classical monocytes were selectively affected by combined Lyn knockout and TLR7 stimulation, we isolated bone-marrow monocytes (93% classical) from naïve mice, treated them with vehicle or R848, and used ELISA to quantify secreted TNF. Consistent with our observations in vivo, Lyn^KO^ classical monocytes were sensitized to R848 treatment, with 50% more production of TNF than WT **(Figure 3D)**. This points to a net immunosuppressive effect of Lyn in monocytes, more closely aligning with its function in classical DCs than macrophages and suggesting that different responses of these cell types of the Lyn^KO^ model stems from different requirements of Lyn and TLR7 for proliferation and differentiation rather than a net function in TLR7 signaling.

### Female single-isoform knockout mice are more susceptible males to myeloid-cell expansion

By 9 months of age, female single-isoform (LynA^KO^, LynB^KO^) knockout mice develop more hallmarks of inflammation than their male counterparts, and female LynA^KO^ mice, but not male LynA^KO^ mice, develop severe splenomegaly (24). To define the potential contributions of TLR7 signaling to the development of this sexual dimorphism, we examined the effect of R848 on male and female WT, LynA^KO^, LynB^KO^, and Lyn^KO^ mice. R848 treatment induced splenomegaly in mice of all four genotypes, and there was no apparent sexual dimorphism in complete Lyn^KO^ animals **(Figure 4A)**. Unlike males, however, female LynA^KO^ mice had more profoundly enlarged spleens than female WT mice in response to R848 treatment.

**Figure 4.**
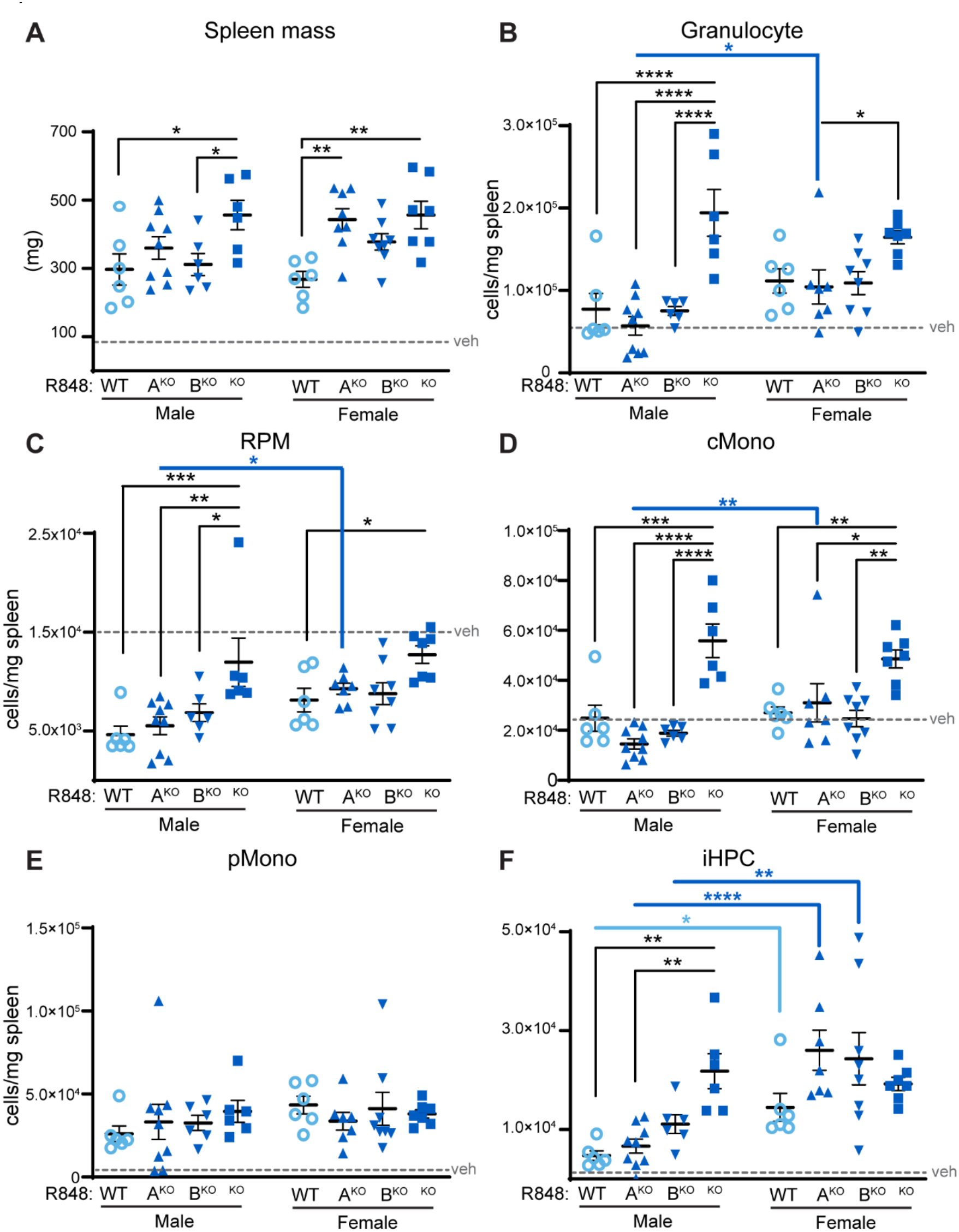
Female LynA^KO^ and female LynB^KO^ mice are more susceptible than males to TLR7-driven expansion of myeloid cells. Male and female WT, LynA^KO^ (A^KO^), LynB^KO^ (B^KO^), and complete Lyn^KO^ (^KO^) mice treated as in Figure 1A with R848 for 3 weeks, aged 13-16-weeks at endpoint. **(A)** Spleen mass of R848-treated mice from two independent experimental timelines. The dotted line indicates the mean spleen mass of all vehicle-treated WT mice (97 mg for males, F 86 mg for females). **(B-F)** Splenocyte populations quantified using flow cytometry, with dotted lines showing comparable cell populations in vehicle-treated WT mice. Myeloid subsets: **(B)** granulocytes, **(C)** red-pulp macrophages, **(D)** classical monocytes, **(E)** patrolling monocytes, and **(F)** iHPCs. Error bars: SEM; n = 6-9. Sig. assessed via 2-way ANOVA with Tukey’s test.

We further found that expansion of only some myeloid subsets was sex-specific. DCs, for instance, were not significantly different in any of the genotypes **(Supplemental Figure 4A)**. Granulocytes, however, were expanded in females of all genotypes but in only complete Lyn^KO^ males. Female LynA^KO^ mice in particular had significantly higher enrichment of splenic granulocytes than male LynA^KO^ mice **(Figure 4B, Supplemental Figure 5A)**. A similar pattern emerged for red-pulp macrophages (although these cells were not expanded as much as other cell types) and classical monocytes **(Figure 4C-D, Supplemental Figure 5B-C)**, with single-isoform expression of Lyn sufficient to restrain population growth in males but not in females. These results suggest that female mice have a higher requirement for Lyn expression, with LynA and LynB working together to restrain responses to TLR7 activation.

Despite the profound enrichment of precursor classical monocytes, sexual dimorphism was minimal in intermediate monocytes **(Supplemental Figure 4B)**, and there were no significant differences in patrolling-monocyte populations **(Figure 4E, Supplemental Figure 5D)**. Again, the most profound effect of TLR7 signaling and Lyn knockout was on iHPCs. In response to R848 treatment, only complete loss of Lyn expression induced significant expansion of splenic iHPCs in male mice. In contrast, there were no significant difference in iHPC enrichment in R848-treated females, even between WT and complete Lyn^KO^. Moreover, iHPCs were significantly more enriched in R848-treated WT, LynA^KO^, and LynB^KO^ females than in their male counterparts **(Figure 4F, Supplemental Figure 5E)**. Again, this suggests that the expanding classical monocyte populations are not completing their normal developmental progression to patrolling monocytes but instead shunted via TLR7 activation to production of inflammation-driven hemophagocyte populations. This alternative pathway reflects a heightened proinflammatory signaling in females and underlies the more stringent requirement for maintaining Lyn expression to regulate this response.

### Lyn^KO^ mice have elevated numbers of inflammatory Sca-1^+^ GMPs

R848-induced expansion of Ly6C^hi^ monocytes originates in the bone marrow, not the spleen (5), so we tested the effects of Lyn deletion on the composition of the bone marrow in untreated mice. There were no differences in overall numbers of nonhematopoietic (CD45^-^) cells or hematopoietic (CD45^+^) cells **(Figure 5A-B, Supplemental Figure 6)**, consistent with a previous observation that other Src-family kinases may compensate for the loss of Lyn to maintain HSC homeostasis (49, 50). We identified hematopoietic stem and progenitor cells (HSPCs) that lacked markers of lineage commitment (CD3, Ter119, Ly6G, B220, CD19, NK1.1, and SiglecF) and expressed, c-Kit^+^, the receptor for Stem-Cell Factor (SCF) (51, 52). Within this population, both Sca-1^+^ cells (LSK^+^) and Sca-1^lo^ cells (LSK^-^) were enriched in bone marrow from untreated Lyn^KO^ mice **(Figure 5C-D, Supplemental Figure 7A-B)**.

**Figure 5.**
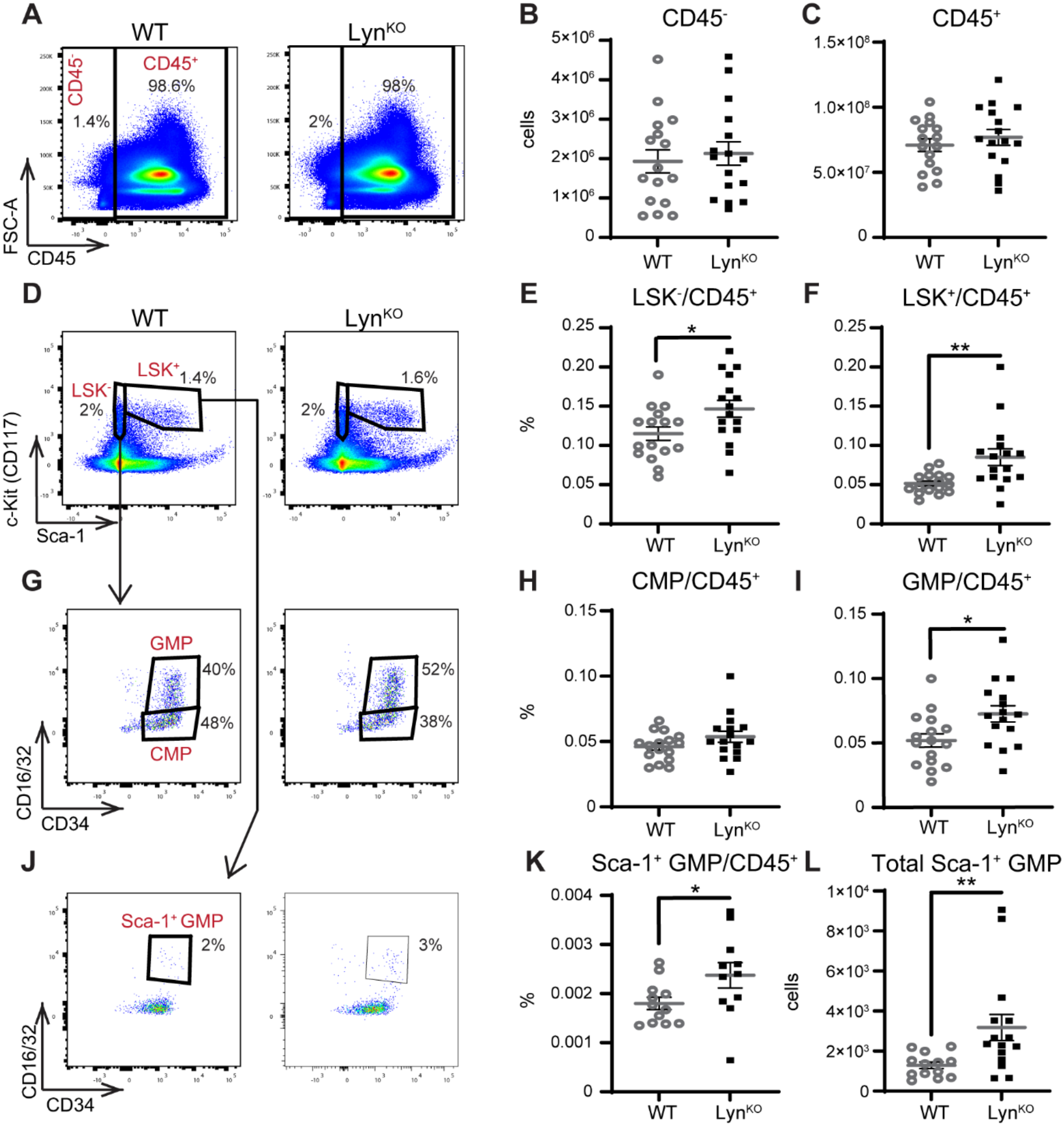
Lyn suppresses development of myeloid progenitor cells. **(A)** Representative flow-cytometry plots showing CD45^-^ and CD45^+^ cells in bone marrow flushed from two femora and two tibiae from 11-12-week-old (8F/8M) WT and (8F/8M) Lyn^KO^ mice. **(B)** Quantification of total live CD45^-^ cells and CD45^+^ cells. **(C)** Representative flow-cytometry plots showing lineage-negative (Ly6G^-^SiglecF^-^ B220^-^CD19^-^NK1.1^-^CD3ε^-^Ter119^-^) c-Kit^+^Sca-1^-^ (LSK^-^), and Sca-1^+^ (LSK^+^) from bone marrow. Full gating scheme in Supplemental Figure 6. **(D)** Fractional content of LSK^-^ cells and LSK^+^ cells within the total CD45^+^ population. **(E)** Representative flow-cytometry plots showing GMPs (CD16/32^+^CD34^+^) and CMPs (CD16/32^-^CD34^+^). **(F-G)** Fractional content of **(F)** CMPs and **(G)** GMPs within the total CD45^+^ population. **(H)** Representative flow-cytometry plots showing Sca-1^+^ GMPs (Sca-1^+^CD16/32^+^CD34^+^). **(I)** Fractional content of Sca-1^+^ GMPs within the total CD45^+^ population. **(J)** Quantification of total Sca-1^+^ GMPs. Error bars: SEM; n = 16. Sig. assessed using nonparametric Mann-Whitney t test.

From the LSK^-^ population, we assigned common myeloid progenitors (CMPs) as CD34^+^ CD16/32^-^ cells and GMPs as CD34^+^CD16/32^+^ (51, 52). Intriguingly, CMPs were unaffected by Lyn knockout **(Figure 5E-F, Supplemental Figure 7C)**, but GMPs were enriched **(Figure 5G, Supplemental Figure 7D)**, suggesting that Lyn regulates CMP-to-GMP differentiation or GMP proliferation. We also quantified Sca-1^+^ GMPs, also known as emergency GMPs (eGMPs), a population identified in TLR7-overexpressing mice (6). Interestingly, bone marrow from untreated Lyn^KO^ mice was enriched in Sca-1^+^ GMPs **(Figure 5H-I)** with 1.5-fold higher abundance than WT **(Figure 5J)**. As re-expression of Sca-1 on GMPs is induced by type-I interferons (53–55), this hallmark of emergency myelopoiesis is likely due to the pre-existing inflammatory environment in Lyn^KO^ mice.

### TLR7 activation exacerbates production of inflammation-induced Sca-1^+^ GMPs in Lyn^KO^ mice

Induced in response to inflammation, Sca-1^+^ GMPs are more highly proliferative and produce more granulocytes and monocytes than homeostatic GMPs (6). We therefore hypothesized that R848 treatment would further enhance production of Sca-1^+^ GMPs in Lyn^KO^ mice **(Figure 6A)**. Indeed, Sca-1^+^ GMPs were enriched 2.5-fold more in Lyn^KO^ bone marrow than in WT bone marrow after 2 weeks of R848 treatment, 5-fold more than in vehicle-treated Lyn^KO^ mice **(Figure 6B)**. Surprisingly, this course of R848 treatment failed to induce accumulation of Sca-1^+^ GMPs in WT mice but increased relative and absolute abundance of these cells in Lyn^KO^ mice **(Figure 6C).** No other progenitor population (LSK^-^, LSK^+^, CMP, or homeostatic GMP) was expanded with R848 treatment in either genotype **(Supplemental Figure 8)**, suggesting that expansion of inflammatory granulocytes, monocytes, and iHPCs in Lyn KO mice in response to TLR7 signaling may be driven primarily by Sca-1^+^ GMPs.

**Figure 6.**
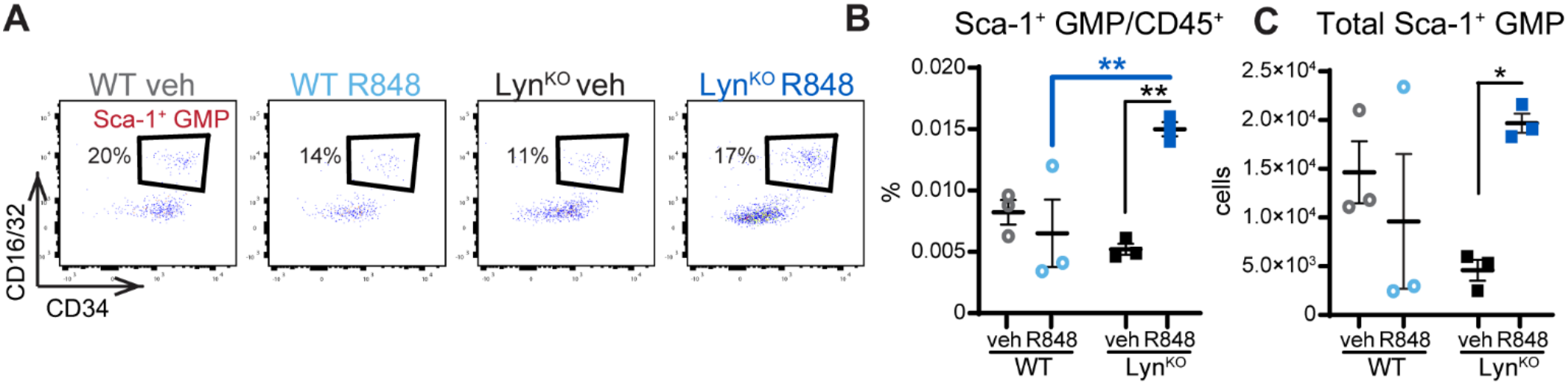
Enrichment of Sca-1^+^ GMPs in bone marrow from R848-treated Lyn^KO^ mice. **(A)** Representative flow-cytometry plots showing subsetting of Sca-1^+^ GMPs in bone marrow flushed from two femora and two tibiae from WT and Lyn^KO^ mice after 2 weeks of treatment with vehicle or R848. **(B)** Fractional content of Sca-1^+^ GMPs within the total CD45^+^ population. **(C)** Quantification of total abundance of Sca-1^+^ GMPs. Error bars: SEM; n = 3. Sig.: 2-way ANOVA with Fisher’s LSD test.

## Discussion

Using chronic application of R848, an agonist of murine TLR7, we have accelerated and synchronized inflammatory activation and decreased the heterogeneity of inflammatory pathology that limited our previous studies of spontaneous autoimmunity in Lyn^KO^ mice. This approach has enabled the assessment of Lyn function in splenic myeloid cells and in emergency myelopoiesis, an early stage in homeostatic failure and progression to autoimmune disease. Our data reveal a requirement for Lyn in suppressing TLR7-driven signaling and specifically restraining systemic expansion of granulocyte and monocyte populations. Lyn is also required to suppress the transition from Ly6C^+^ classical monocytes to iHPCs and limit production of TNF by monocytes in response to direct TLR7 stimulation. Furthermore, deletion of Lyn alone results in increased CD80/86 expression by classical monocytes and iHPCs, suggesting that, in addition to mediating hemophagocytosis, iHPCs may have antigen presenting and co-stimulatory capabilities.

Recent studies of have revealed subsets of B cells, monocytes, and plasmacytoid (p)DCs that express X-linked *TLR7* from both chromosomes, indicating a failure of X inactivation (56). In addition, a long non-coding RNA that mediates X-chromosome inactivation in some immune cell types, X-inactive-specific transcript (XIST), is itself a TLR7 agonist (57). Our previous studies using aged isoform-specific Lyn-knockout mice demonstrated that some myeloid-cell populations in female mice, especially among mononuclear phagocytes, proliferate more and upregulate pro-inflammatory markers more than their male counterparts (24). We now find that that female LynA^KO^ and LynB^KO^ mice are more prone to expansion of granulocytes, classical monocytes, and iHPCs in response to TLR7 activation, indicating a more stringent requirement for Lyn expression in females than in males.

We found that untreated Lyn^KO^ mice have more GMPs, but not CMPs, than WT mice, despite having similar overall bone-marrow cellularity. In addition, our studies revealed a Sca1^+^ subset of GMPs, reminiscent of the eGMPs found in TLR7-overexpressing mice, which are more proliferative and produce more differentiated progeny than homeostatic GMPs (6, 58). The increase in GMPs and Sca-1^+^ GMPs in Lyn^KO^ mice likely both contribute to the increased numbers of granulocytes and classical monocytes in the bone marrow and spleen, and indirectly to the differentiation of iHPCs. The presence Sca-1^+^ GMPs in these young Lyn^KO^ mice suggests ongoing inflammation in the absence of Lyn, which leads to persistent emergency myelopoiesis. We also show that Sca-1^+^ GMPs expand in response to TLR7 signaling in Lyn^KO^ mice but not in WT mice, further suggesting that Lyn is required to restrain proliferation or differentiation of inflammatory Sca-1^+^ GMPs. Others have shown that Lyn is required to restrain signaling in response to GM-CSF, CSF-1, IL-3, and G-CSF in myeloid progenitor cells (20, 49, 50). Therefore, Lyn may directly regulate the response of progenitors to myeloid differentiation inducing cytokines produced during TLR7-driven inflammation or, alternatively, Lyn may negatively regulate the production of these cytokines from other cells thereby dampening myelopoiesis. Future studies will dissect myeloid progenitor intrinsic vs. extrinsic effects of Lyn during TLR-driven emergency myelopoiesis. It is interesting that Lyn^KO^ mice have both Sca-1^+^ GMPs and iHPCs in the steady state and that these emergency myeloid progenitors and hemophagocytes are seen in the same settings of TLR7-driven inflammation, perhaps suggesting that eGMPs give rise to the Ly6C+ classical monocytes that produce iHPCs. Alternatively, Lyn may directly inhibit TLR7 signaling in Ly6C+ classical monocytes as cell-intrinsic TLR7 signaling drives iHPC differentiation from monocytes.

We have demonstrated that Lyn is required to suppress TLR-driven expansion of myeloid cells, specifically in the granulocyte and mononuclear phagocyte lineages, and that loss of Lyn results in hyperactivated and proinflammatory myeloid cells and chronic inflammation. Our data suggest that female LynA^KO^ and LynB^KO^ mice are more susceptible to this TLR7-driven myeloid cell expansion than their male counterparts, a result likely underlying the more severe myeloproliferative disease seen in aged female LynA^KO^ mice (24). Lastly, we show that at baseline Lyn^KO^ mice have more inflammation-induced Sca-1^+^ GMPs than WT mice, and this increases with chronic TLR7 stimulation. Taken together, we hypothesize that the loss of Lyn can result in early inflammation-induced Sca-1^+^ GMPs which may be primed to proliferate and differentiate into Ly6C^+^ monocytes and iHPCs after short-term chronic TLR7 stimulation. It is then possible that this myelopoiesis phenotype can promote more inflammation and ultimately drive autoreactive B cells and development of lupus like autoimmunity.

## Acknowledgements

We thank Drs. Erandika Senevirathne, Anders Lindstedt, and William Kanagy for feedback and discussion. We also thank Orion Rainwater, Shannah Serres, Abby Beyer, Silvia Toledo Ramos, and the mouse behavioral core for their support. Many thanks also to Lucy Li for valuable feedback and discussion and to Dr. Ben Brian for artwork and discussion.

## Contact emails

(MLS), (NKT), (EJB), (JTG), (JAH), (TSF)

## Contributions

Conceptualization-Equal (MLS, TSF), Data Curation-Equal (MLS, TSF), Data Curation-Supporting (JTG, EJB) Formal analysis-Equal (MLS, TSF), Formal analysis-Supporting (NKT, JAH), Funding acquisition-Lead (TSF), Funding acquisition-Supporting (MLS, JTG, JAH), Investigation-Lead (MLS), Investigation-Supporting (JTG, EJB), Methodology-Equal (NKT, MLS, TSF), Project administration-Lead (TSF), Resources-Lead (TSF), Supervision-Lead (TSF), Supervision-Supporting (MLS, JH), Validation-Lead (TSF), Visualization-Equal (MLS, TSF), Writing-original draft-Equal (MLS, TSF), Writing-original draft-Supporting (NKT, EJB, JTG, JAH), Writing-reviewing and editing-Equal (MLS, TSF), Writing-reviewing and editing-Supporting (NKT, EJB, JTG, JAH)

---

**Supplemental Figure 1:**
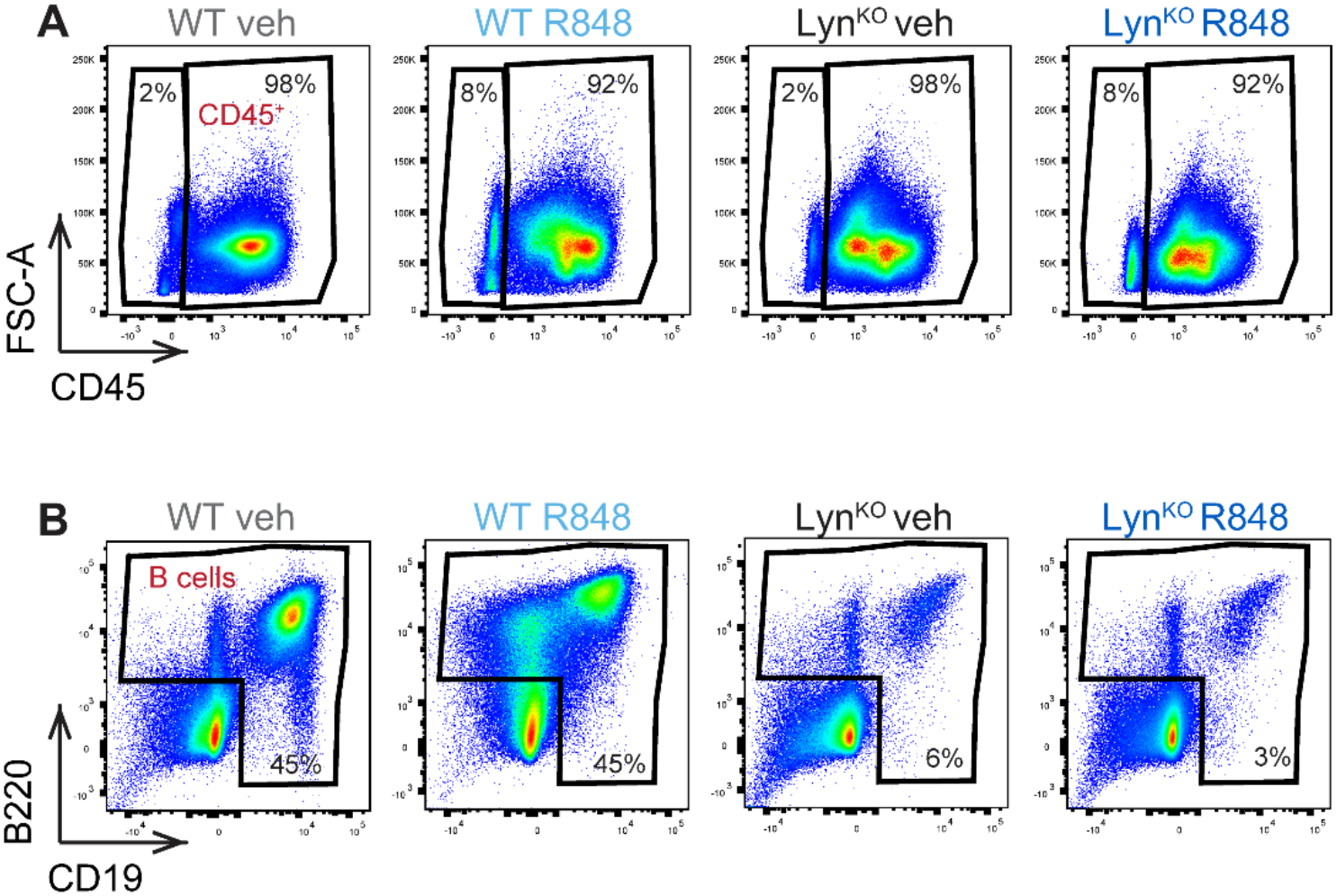
Subsetting of hematopoietic cells, non-hematopoietic cells, and B cells in spleens from vehicle- and R848-treated mice. Representative flow-cytometry gates of **(A)** hematopoietic and non-hematopoietic cells and **(B)** B cells from single, live splenocytes from a vehicle-treated and R848-treated WT and Lyn^KO^ mice in Figure 1

**Supplemental Figure 2:**
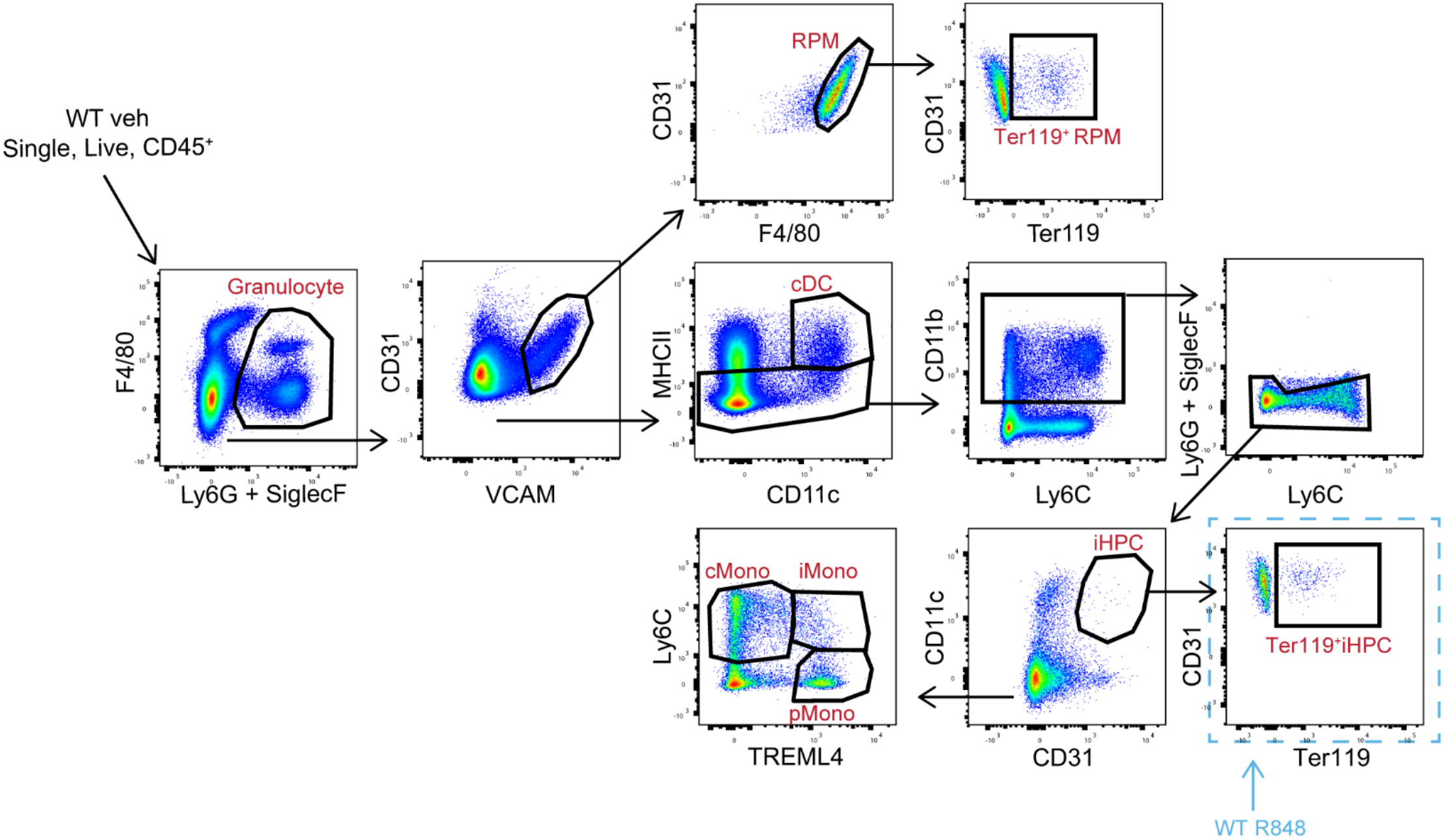
Subsetting of splenic myeloid cells. Representative flow-cytometry gates from single, live, hematopoietic splenocytes from a vehicle-treated WT mouse in Figure 1. End-gate population assignments are labeled. As Ter119^+^ iHPCs are not normally found in WT mice, an example from an R848-treated WT mouse is substituted.

**Supplemental Figure 3:**
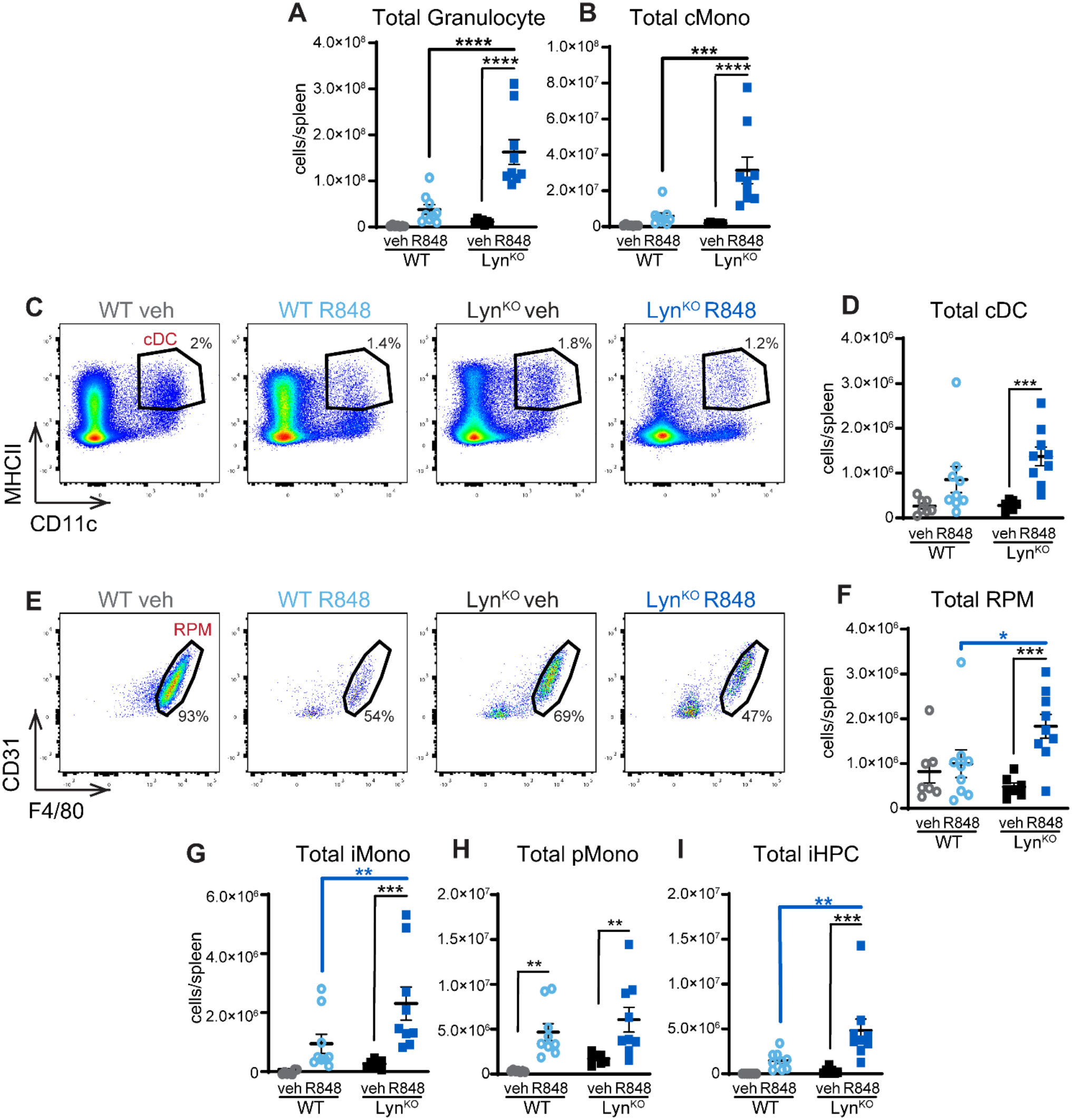
Selective expansion of myeloid cells in spleens from R848-treated Lyn^KO^ mice. Subsetting of splenic myeloid cells from 4-week experiments in Figure 1, gated as in Supplemental Figure 2. **(A-B)** Quantification of total numbers of splenic **(A)** granulocytes and **(B)** classical monocytes. **(C)** Representative gating of cDCs. **{D)** Quantifica­tion of total cDCs. **(E)** Representative gating of red-pulp macrophages. **(F-l)** Quantification of **(F)** red-pulp macrophages, **(G)** intermediate monocytes, **(H)** patrolling monocytes, and **(I)** iHPCs. Error bars: SEM; n = 6-9. Sig.: 2-way AN OVA with Fisher’s LSD test.

**Supplemental Figure 4:**
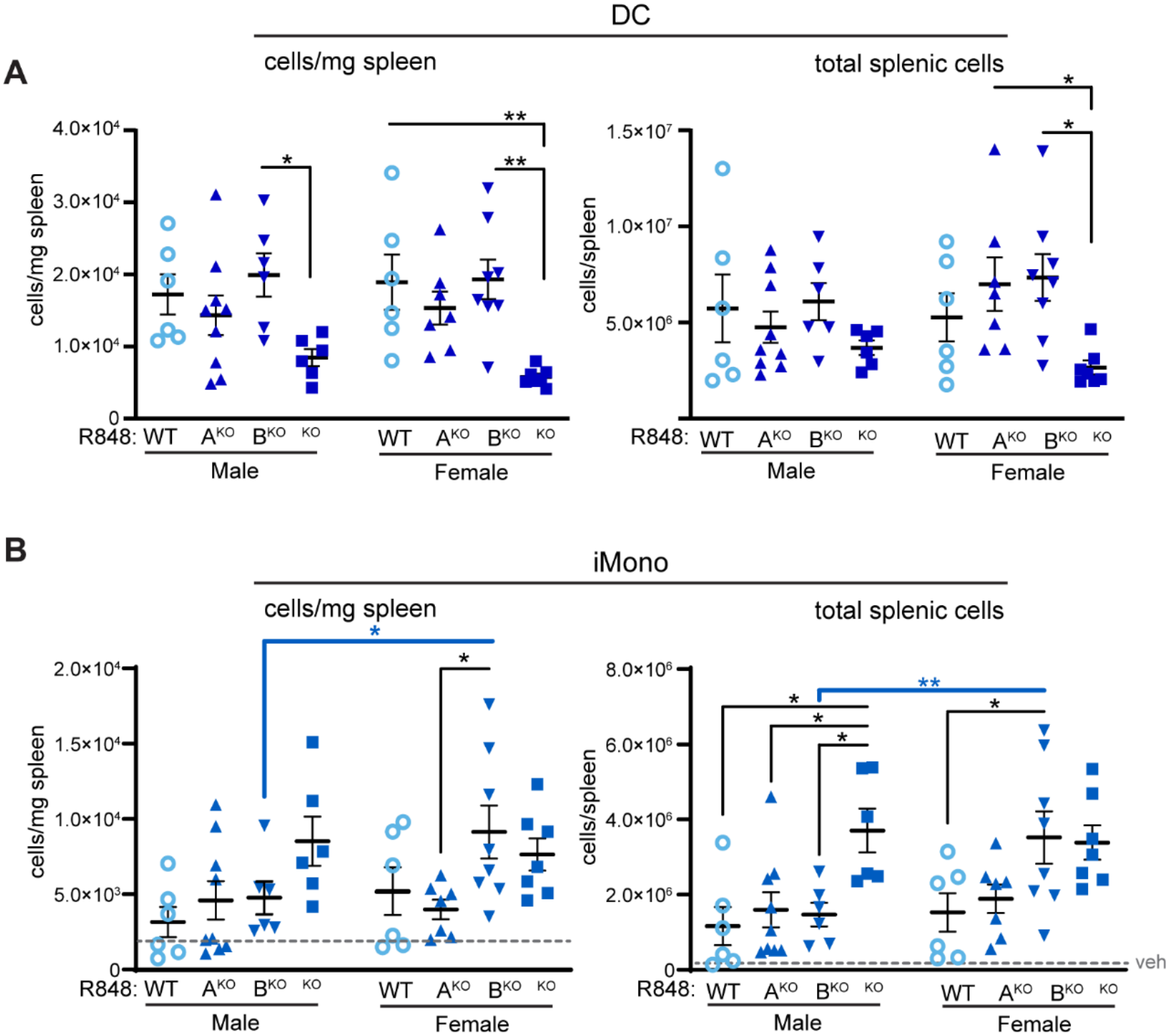
DCs and Intermediate monocytes in male and female mice. 13-15-week-old male and female mice in the Lyn-knockout series were treated as in Figure 1A with R848 for 3 weeks. Quantification of splenic **(A)** dendritic cells and (B) intermediate monocytes. Error bars: SEM; Sig, was assessed via 2-way ANOVA with Tukey’s multi­ple comparisons test.

**Supplemental Figure 5:**
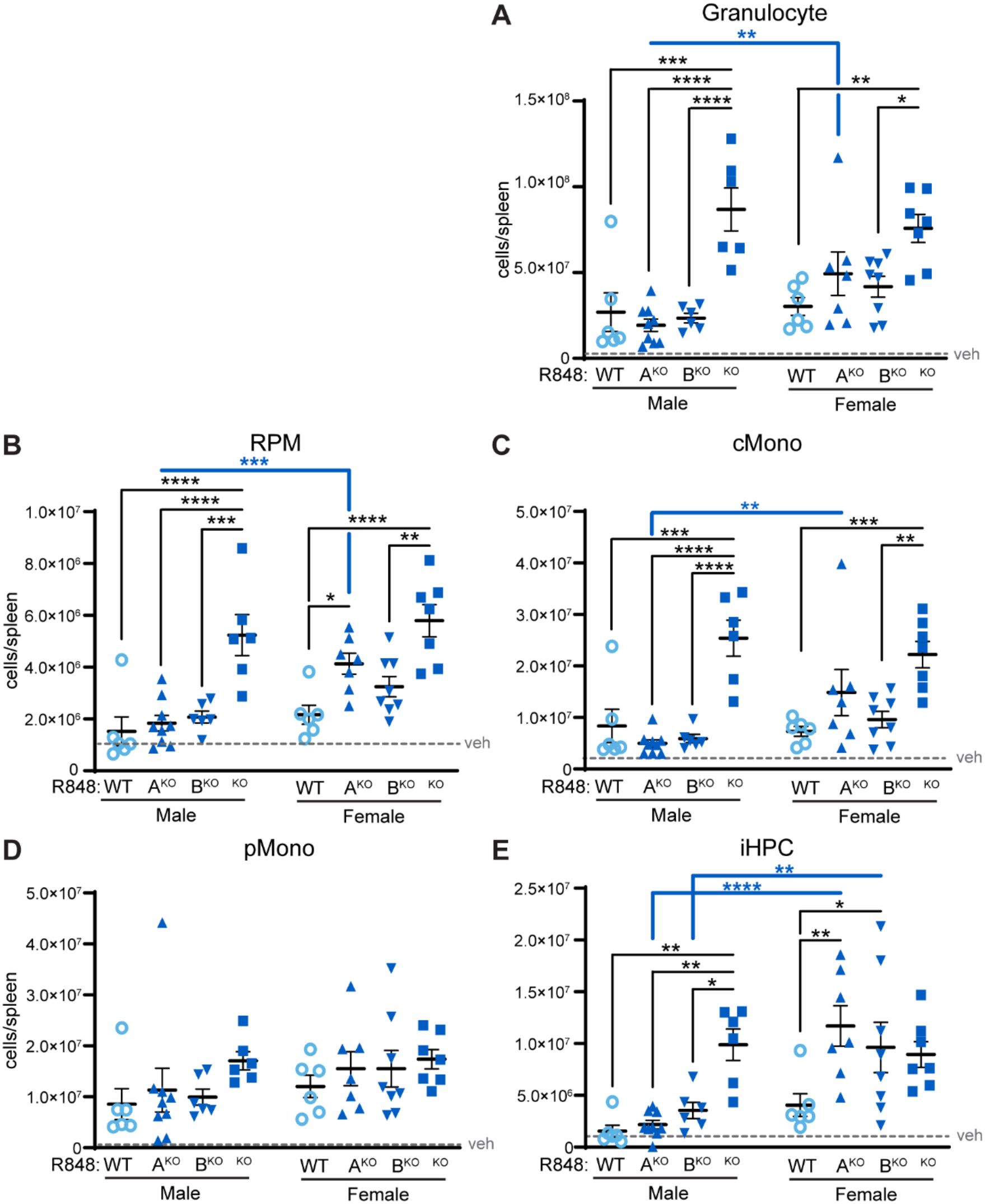
Female LynA^K0^ and female LynB^K0^ mice are more susceptible than males to TLR7-driven expansion of myeloid cells. Total numbers of splenic **(A)** granulocytes, **(B)** red-pulp macrophages, **(C)** classical mono­cytes, (D) patrolling monocytes, and (E) iHPCs in experimental animals from Figure 4. Error bars: SEM; Sig, was assessed via 2-way ANOVA with Tukey’s multiple comparisons test.

**Supplemental Figure 6:**
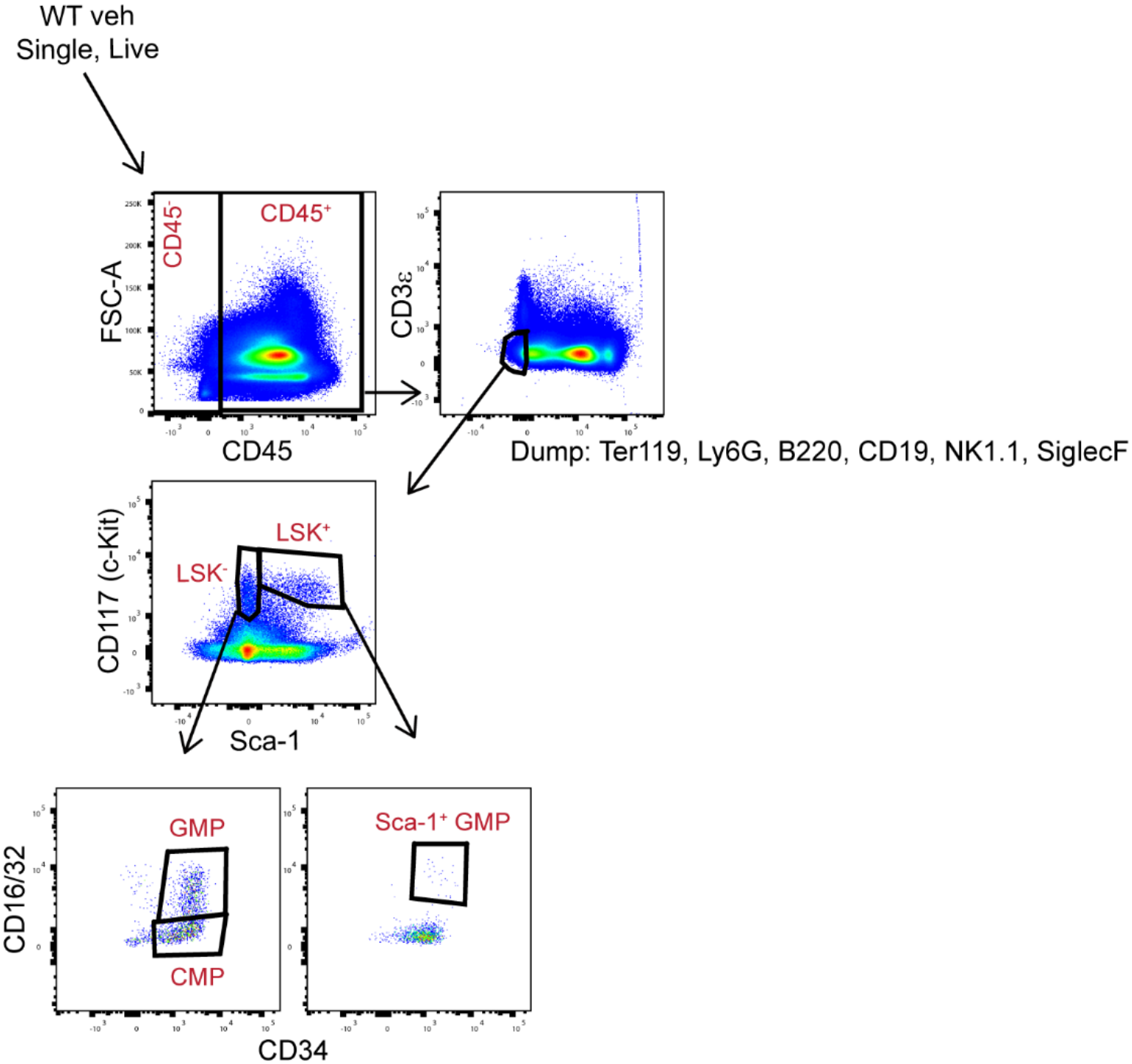
Bone-marrow subsetting. Representative flow-cytometry gates from single, live, bone-marrow cells from a vehicle-treated WT mouse. End-gate population assignments are labeled.

**Supplemental Figure 7:**
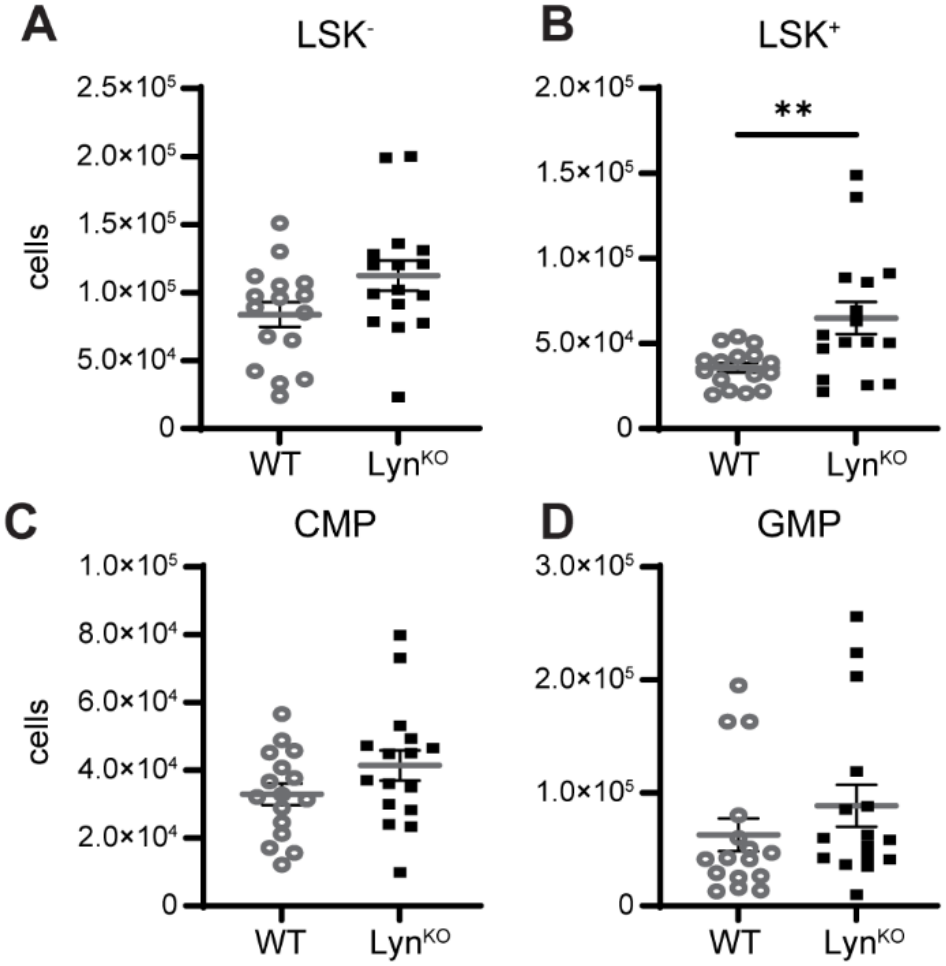
Quantification of total progenitor cells in bone marrow from untreated mice. Quantification of total bone-marrow cells from experiments in Figure 5, including **(A)** LSK^-^ cells, **(B)** LSK^+^ cells, **(C)** CMPs, and **(D)** GMPs.

**Supplemental Figure 8:**
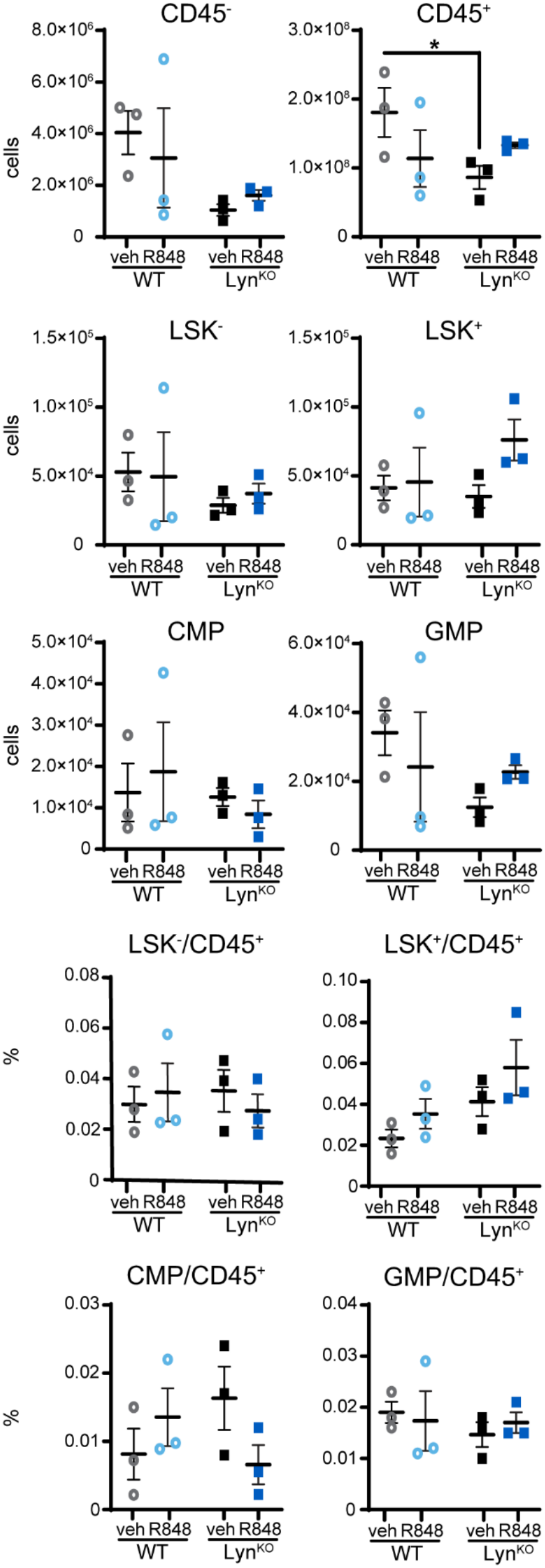
No differences in other progenitor populations in bone marrow from R848-treated mice. Quantification of cells from experiments in Figure 6. Error bars: SEM; n = 3.Sig.: 2-way ANOVA with Fisher’s LSD test.

